# IRF5-mediated innate immune responses in transgender men during testosterone-based gender-affirming hormone therapy

**DOI:** 10.64898/2026.12.15.773550

**Authors:** Meret Harbeck, Maria Pujantell, Pia Bertram, Heike Hildebrandt, Silke Giesemann-Jansen, Jana Hennesen, Arne Düsedau, Sebastian Schloer, Nikolaos-T. Skenteris, Andrea Pirosu, Benjamin Grünhagel, Janna M. Claussen, Sophia Swelim, Larissa Geiken, Leon Filla, Mirjam Bath, Alma Leonhardt, Lena Foaleng, Christoph Dorn, Marcus Altfeld

## Abstract

**Background:** Gender-affirming hormone therapy (GAHT) is a central component of transgender health care. However, the immunological consequences of GAHT remain poorly understood, despite emerging reports of clinical consequences for autoimmune diseases.

**Objective:** This study investigated the impact of GAHT with testosterone on innate immunity, focusing on interferon regulatory factor 5 (IRF5) expression in plasmacytoid dendritic cells (pDCs), a key driver of type-I interferon (IFN-I) and pro-inflammatory cytokine production.

**Methods:** Longitudinal blood samples from transgender men (n=9) were collected at baseline and after 7 months of testosterone therapy. IRF5 protein levels were assessed and cytokine responses were measured in TLR7-stimulated pDCs by flow cytometry.

**Results:** IRF5 expression in pDCs significantly decreased during testosterone therapy, and IRF5 levels in pDCs inversely correlated with testosterone plasma levels (R=-0.62, p=0.006). Baseline IRF5 expression in pDCs prior to TLR7 stimulation was significantly associated with the percentage of TNFα-producing pDCs (R= 0.6120, p=0.007), and TNFα production by pDCs decreased during testosterone therapy.

**Conclusion:** This study demonstrates that GAHT with testosterone is associated with reduced IRF5 expression in pDCs and a trend toward lower TNFα production by pDCs, suggesting a potential immunological mechanism for the described amelioration of autoimmune diseases in transgender men during GAHT.

## Introduction

Gender-affirming hormone therapy (GAHT) is an important pillar of transgender health care. GAHT is associated with significant improvements in mental health, reduced psychological distress and enhanced quality of life for transgender and gender-diverse people who choose to undergo treatment (1–4). When administered under medical supervision, GAHT is reported to be generally safe, with good clinical outcomes and rare adverse events (5, 6). While the psychosocial benefits of GAHT are increasingly well-documented, the biological effects of hormonal changes on the immune system remain insufficiently understood. Increasing evidence from studies in cisgender individuals indicates that generally, estrogens tend to enhance immune responses, whereas androgens have been shown to suppress immune function (7–11). Consistent with these effects in cisgender individuals, several case reports and small case studies have described the development of autoimmune diseases in transgender women undergoing GAHT with estradiol, including systemic sclerosis and systemic lupus erythematosus (SLE) (12–15). In contrast, case reports of transgender men have described improvements in pre-existing autoimmune diseases, including autoimmune hepatitis and cutaneous lupus, during testosterone therapy, enabling a reduction in immune-suppressive medication (16, 17).

A hallmark of many autoimmune diseases, including SLE or rheumatoid arthritis, are elevated Type-I Interferon (IFN) responses and increased pro-inflammatory cytokine levels (18–24). Previous studies by our group and others have shown that IFNα production by plasmacytoid dendritic cells (pDCs) is higher in cisgender women compared to cisgender men (25–27), and that IFN-I responses are downregulated during testosterone therapy in transgender men (28, 29). IFNα production is tightly regulated by IFN regulatory factors (IRFs), and sex steroid hormones have been suggested to regulate IRFs expression and function (30–33). A recent prospective study in transgender men initiating GAHT with testosterone indicated that IRF7 is downregulated in the course of treatment (29). Another key transcription factor, IRF5, which mediates type-I IFN-responses in pDCs and regulates the production of proinflammatory cytokines like TNFα and IL-6 (34, 35), has been shown to be higher expressed in cisgender women than in cisgender men and to be regulated by estrogens (32, 33). In the context of autoimmune diseases, IRF5 is an important modulator of immunity to self, as polymorphisms in the *irf5* gene are associated with increased susceptibility to multiple autoimmune diseases, such as SLE (36–38), rheumatoid arthritis (39), Sjögren syndrome (40–42), multiple sclerosis (43), systemic sclerosis (44) and Crohn’s disease (45). High IRF5 expression has furthermore been associated with increased IFNα production and high-risk SLE subtypes, identifying IRF5 as a potential biomarker and drug target for IFN-driven autoimmune diseases (32, 41, 46, 47).

Here, we investigated the impact of testosterone-based GAHT on IRF5 expression in pDCs in a longitudinal cohort of transgender men and demonstrate that IRF5 protein expression in pDCs declines during testosterone treatment, resulting in diminished TNFα responses by these cells. Together, our data suggest that sex steroid-mediated regulation of innate immune cell pathways may contribute to the modulation of autoimmune disease risks observed in transgender individuals undergoing GAHT.

## Results

### *Increase of plasma testosterone levels and reduction of estradiol levels in* transgender men

The aim of GAHT in transgender men is to achieve testosterone levels within the adult male reference range while suppressing estradiol production through negative feedback of the hypothalamic-pituitary-gonadal axis, thereby inducing phenotypic changes. To evaluate the study participant’s sex hormonal status over the course of testosterone treatment, circulating sex steroid hormones were quantified in plasma samples collected at TP0 and TP3. As shown in Figure 1, testosterone levels increased significantly over the course of GAHT (p= 0.004). At the same time, estradiol levels had declined by TP3, but this reduction did not reach statistical significance (p= 0.496), largely due to low estradiol levels in several participants already prior to GAHT initiation. Taken together, the significant increase of testosterone levels and the reduction of estradiol levels in transgender men during GAHT established a physiological framework to investigate the effects of sex steroid modulation on IRF5 expression and cytokine production by pDCs.

**Figure 1.**
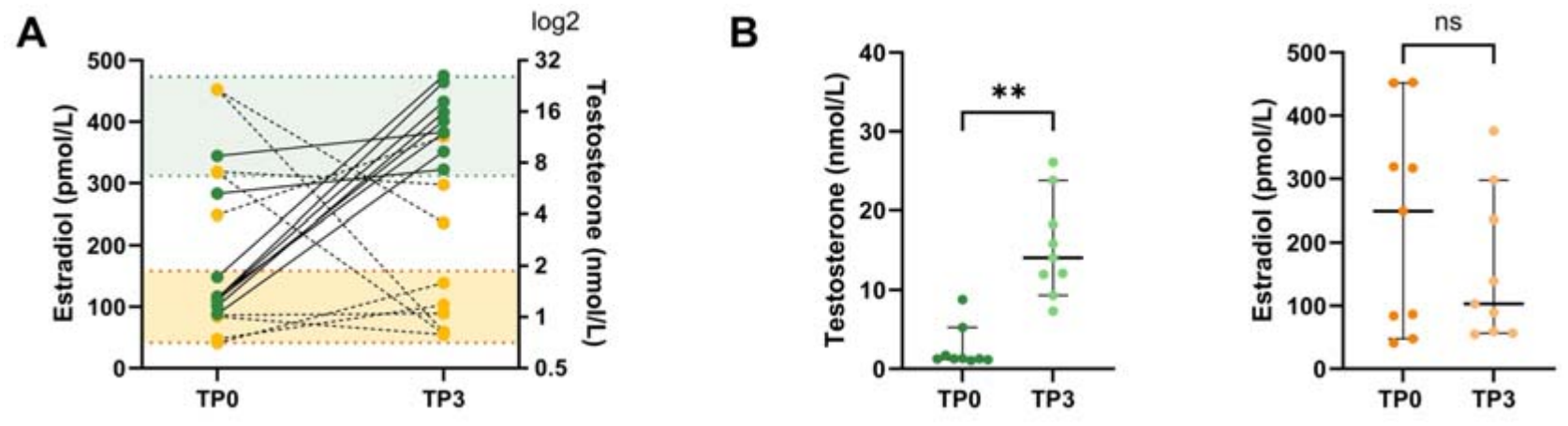
Testosterone and estradiol plasma levels during GAHT with testosterone. Testosterone and estradiol plasma levels of nine transgender men were evaluated. (A) Green dots represent testosterone values and yellow dots represent estradiol values; shaded areas indicate the respective physiological reference ranges in adult men (total testosterone levels: 6,7 - 25,7 nmol/L and estradiol levels: 41.5 - 158,6 pmol/L). (B) Testosterone levels significantly increase during GAHT (p= 0.004). Estradiol levels did not significantly change during GAHT (p= 0.496). Wilcoxon signed-rank test.

### Reduction of IRF5 levels in pDCs correlated with testosterone levels

IRF5 has been shown to be a critical mediator of IFN- and pro-inflammatory pathways and differences in IRF5 expression between cisgender women and men have been associated with sex-specific differences in immunity (32, 33). To assess whether baseline IRF5 expression in pDCs was affected by GAHT with testosterone in transgender men, IRF5 protein levels were quantified in pDCs using multiparameter flow cytometry. PBMCs were stained with fluorescent antibodies against immune cell markers to identify pDCs, defined as lineage-negative (CD3^-^, CD19^-^, CD14^-^, CD56^-^), CD11c^-^, HLA-DR^+^ and CD123^+^ immune cells, as shown in Figure 2A. Intracellular staining for IRF5 was performed following permeabilization, and the mean fluorescence intensity (MFI) and the percentage of IRF5-positive pDCs was determined using an unconjugated primary antibody directed against IRF5 and an AF488-labeled secondary antibody. While the percentage of IRF5-positive cells indicate how many pDCs express the protein, the MFI reflects the average IRF5 expression level per cell within the population and is used to assess the relative abundance of the protein across groups. As shown in Figure 2B and 2C, both baseline IRF5 expression MFI in pDCs (p = 0.03) and the percentage of IRF5-positive pDCs (p = 0.04) significantly declined during GAHT with testosterone.

**Figure 2.**
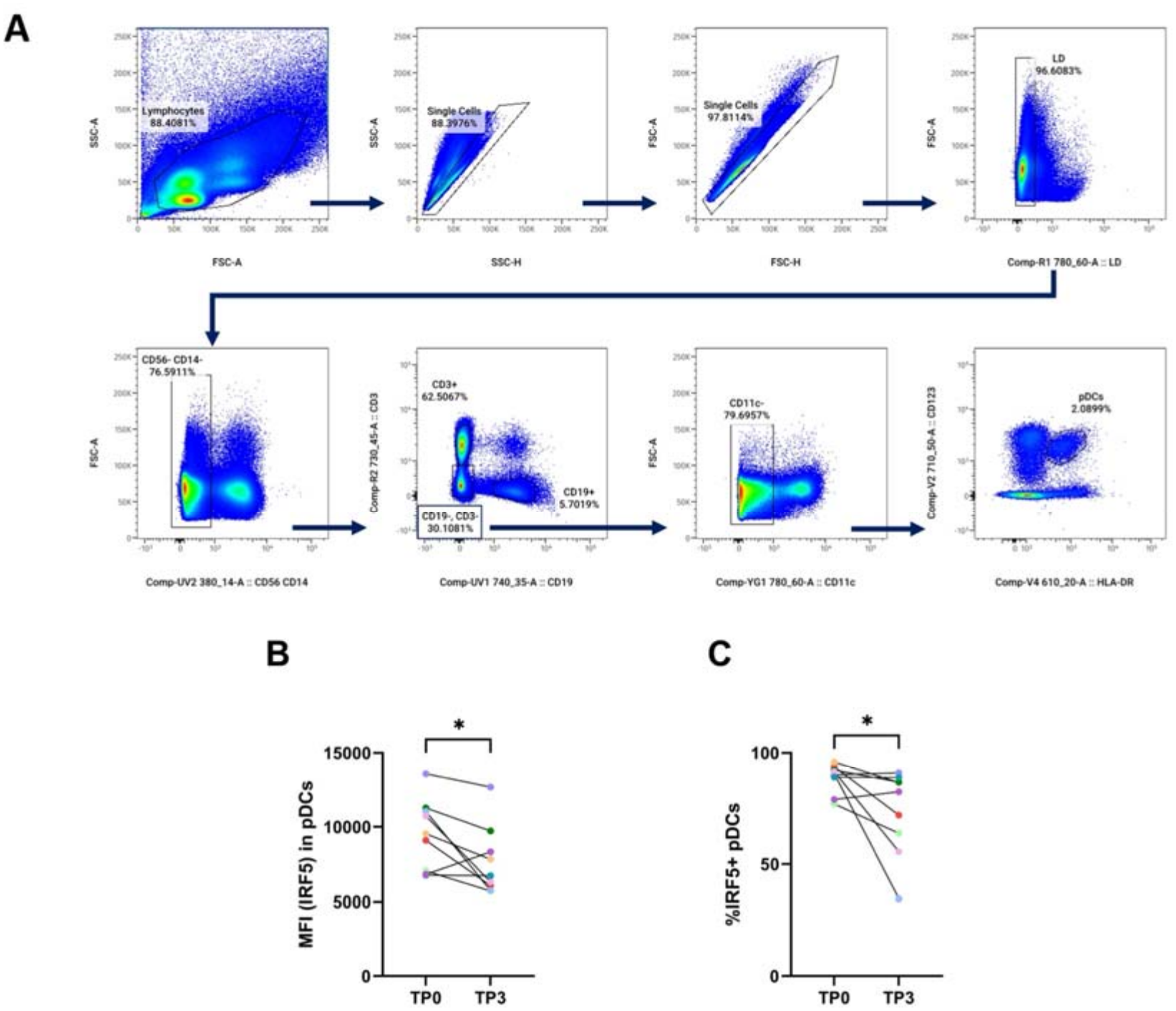
Baseline IRF5 expression in pDCs during GAHT with testosterone. Blood samples of nine transgender men were collected at baseline (TP0) and at a mean of 208 days on GAHT (TP3). (A) Representative gating strategy for the identification of pDCs in PBMCs from one donor. Singlet PBMCs were selected based on side scatter (SSC) and forward scatter (FSC) characteristics, followed by exclusion of dead cells using a viability dye. Lineage-negative cells (CD3^-^, CD19^-^, CD14^-^, CD56^-^) were identified to exclude T-cells, B-cells, monocytes and NK cells. pDCs were defined as CD11c^-^, HLA-DR^+^ and CD123^+^ cells. (B) IRF5 protein levels in pDCs were quantified by measuring the mean fluorescent intensity (MFI). (p= 0.027) **(C)** Percentage of IRF5+ pDCs relative to all pDCs. (p= 0.039). Wilcoxon signed-rank test.

To assess the impact of sex steroid levels on IRF5 expression in pDCs, we subsequently correlated plasma levels of testosterone and estradiol concentrations with both IRF5 levels in pDCs and the percentage of IRF5-positive pDCs. The decrease in baseline IRF5 expression of pDCs and IRF5-positive pDC percentages were both significantly correlated with increasing plasma testosterone levels (R=-0.622 and p = 0.006 for MFI and R =-0.560 and p = 0.015 for percentage IRF5+ pDCs) (Figure 3). In contrast, no significant correlations were observed between estradiol levels and IRF5 expression or IRF5-positive pDC frequencies. Taken together, these data demonstrate that testosterone-based GAHT in our cohort of nine transgender men resulted in a significant decline in both IRF5 expression in pDCs and in the frequency of IRF5-positive pDCs.

**Figure 3.**
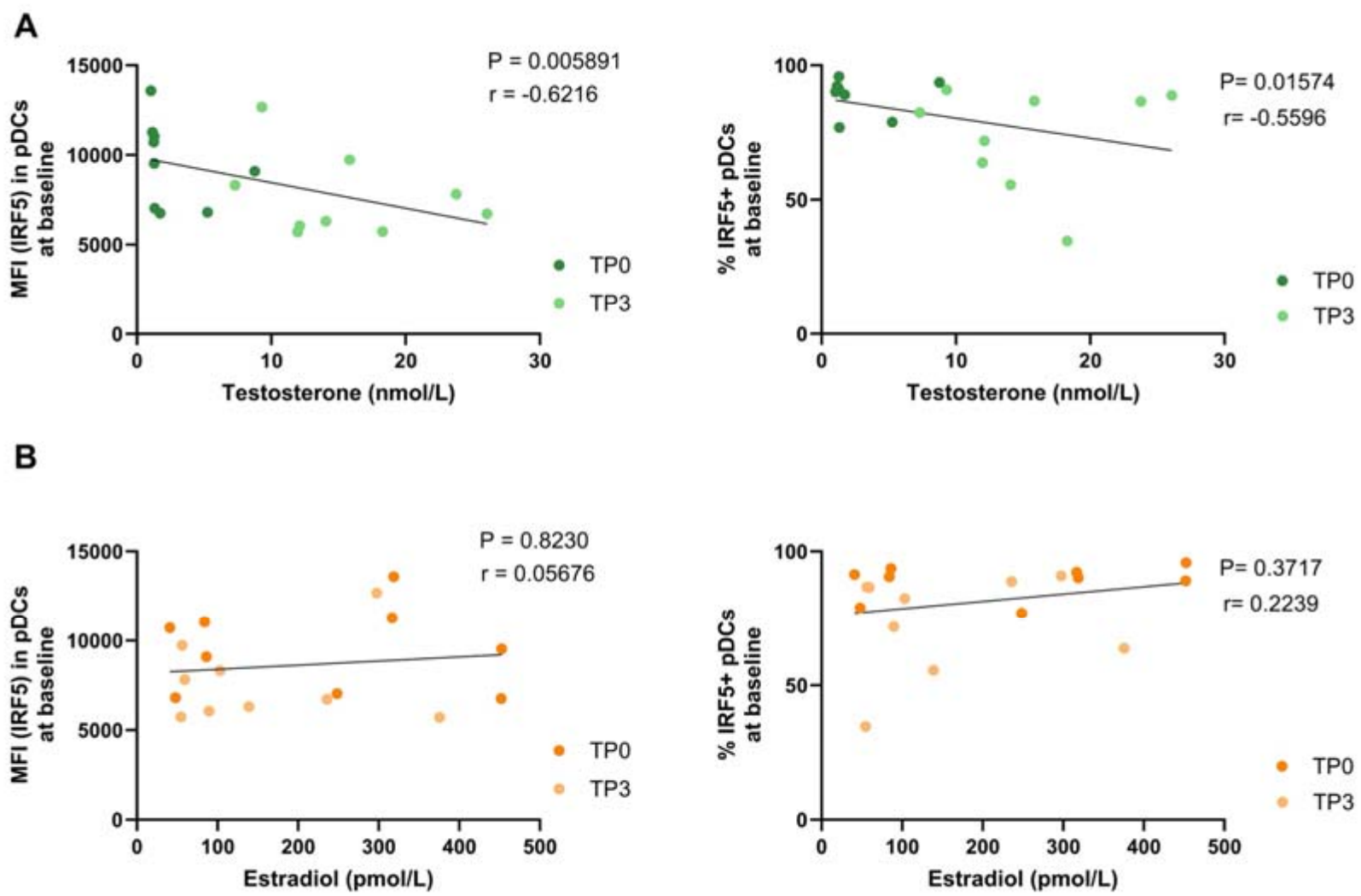
Correlation of baseline IRF5 levels in pDCs with sex steroid hormone levels. (A) Baseline IRF5 levels in pDCs shows a significant negative correlation with plasma testosterone levels for both MFI (R=-0.622; p= 0.006) and percentage of IRF5+ pDCs (R=-0.560; p= 0.016). (B) Baseline IRF5 levels in pDCs do not correlate with plasma estradiol levels (MFI: R= 0.057, p= 0.823 and percentage of IRF5+ pDCs: R= 0.224; p= 0.372). Correlations were calculated using Spearman’s rank correlation coefficient.

### *Downstream effects of changes in IRF5 expression during GAHT for cytokine* production by pDCs

Previous studies have described changes in cytokine production of immune cells during GAHT (28, 29), including functional changes in pDC responses following TLR7, a receptor involved in antiviral immunity and associated with the susceptibility to SLE (48–50). Therefore, we investigated the relationship between GAHT with testosterone, changes in IRF5 expression in pDCs and cytokine production of pDCs following stimulation with the synthetic TLR7 agonist CL097. Cytokine production by pDCs was quantified by intracellular cytokine staining using antibodies directed against TNFα, IFNα and IFNα2b. TNFα production by pDCs increased significantly following TLR7 stimulation compared to unstimulated control conditions (Figure 4A and 4B with p <0.0001). As shown in Figure 4C, frequencies of TNFα-producing pDCs declined over the course of testosterone therapy from an average of 36,95% TNFα-positive pDCs at TP0 to 28,44% TNFα-positive pDCs at TP3; however, these differences did not reach statistical significance (p= 0.13). Moreover, a trend toward a negative correlation between the percentage of TNFα-producing pDCs and plasma testosterone levels in plasma was observed among the study participants (R=-0.43 and p= 0.077; Figure 4D). Importantly, the IRF5 expression by pDCs (MFI) showed a highly significant positive correlation with the frequency of TNFα-producing pDCs (R= 0.61 and p= 0.007; Figure 4E). Taken together, these findings indicate a link between testosterone levels, IRF5 expression and TNFα production by pDCs. Overall, these data demonstrate that GAHT with testosterone results in a reduction of TNFα-producing pDCs that was associated with a reduction of IRF5-expression in pDCs.

**Figure 4.**
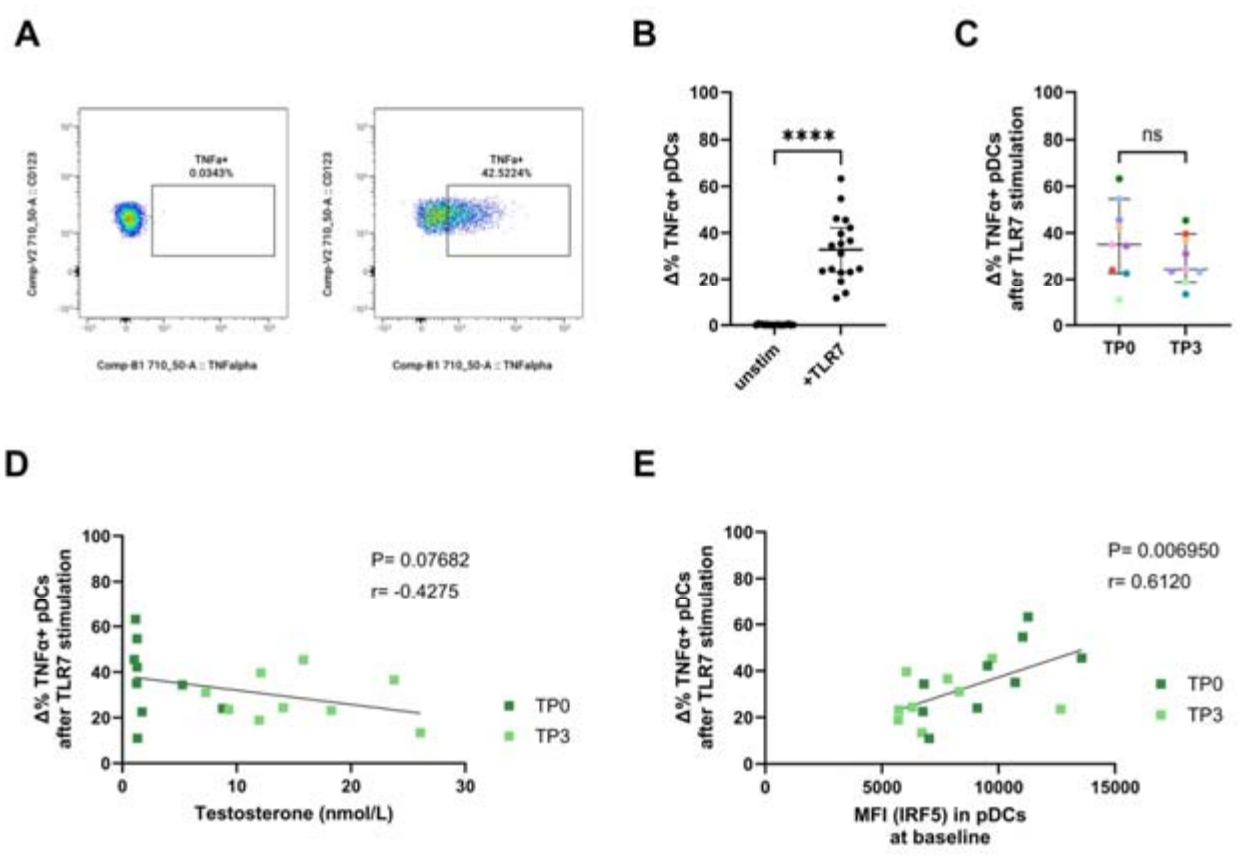
TNFα production by pDCs during GAHT and correlation with testosterone and baseline IRF5 levels. pDCs from nine transgender men at TP0 and TP3 were stimulated with CL097 for 5 hours or left unstimulated. (A) Representative, manual TNFα gate in pDC population from one donor for the unstimulated (left) and TLR7-stimulated (right) condition. (B) TLR7 stimulation significantly increased the percentage of TNFα-producing pDCs compared to unstimulated controls (p <0.0001). (C) The frequency of pDCs producing TNFα declined between TP0 and TP3, but did not show statistically significant differences (P= 0.129). Wilcoxon signed-rank test. (D) The frequency of TNFα-producing pDCs showed a trend towards negative correlation with plasma testosterone levels (R=-0.428, p= 0.077). (E) The percentage of TNFα-producing pDCs showed a significant positive correlation with IRF5 baseline levels in pDCs (R= 0.612, p= 0.007). Correlations were calculated using Spearman’s rank correlation coefficient.

## Discussion

GAHT is a well-established and safe component of transgender health care, with growing evidence indicating that access to GAHT is associated with significant improvements in psychological well-being and overall quality of life among transgender and gender-diverse individuals (1–5). As the use of GAHT continues to increase, there is an increasing need to understand the immunological effects of sex steroid hormone treatment and its long-term implications for transgender health, particularly with regard to autoimmune disease risk. In this study, we investigated changes in IRF5 expression, a transcription factor associated with autoimmune disease risk, and cytokine responses in pDCs over the course of testosterone therapy in transgender men. We show that baseline IRF5 expression in pDCs declines significantly during GAHT and correlates with rising plasma testosterone levels, and that this decline is functionally linked to a reduced TNF-producing capacity of pDCs. Given that IRF5 is a key transcription factor regulating pro-inflammatory cytokine production, and that genetic variants in IRF5 are firmly established as susceptibility loci for autoimmune diseases such as SLE, rheumatoid arthritis and Sjögren syndrome (34, 36, 37, 39, 41), these findings provide a novel mechanistic link between testosterone-driven hormonal changes and immune pathways directly relevant to autoimmune disease pathogenesis. To our knowledge, this is the first study to characterize IRF5 regulation during GAHT in transgender individuals, and the findings offer a biologically plausible explanation for the clinically observed shifts in autoimmune disease activity reported in transgender people during hormone therapy.

With regard to IRF5 specifically, our data show that baseline IRF5 levels in pDCs decline over the course of testosterone therapy, suggesting a hormonally regulated mechanism of IRF5 expression. No prior studies have examined IRF5 expression in transgender individuals. However, our findings are consistent with previous work in cisgender individuals showing that baseline IRF5 levels in pDCs are higher in cisgender women than in cisgender men (32), a difference plausibly attributable to the comparatively higher testosterone levels in cisgender men. A recent study by Lakshmikanth et al. (29) demonstrated that IRF7, a regulator of IFN responses closely related to IRF5, declined in pDCs during testosterone therapy in transgender men, illustrating that multiple IRF-dependent immunological pathways can be modulated by testosterone, although that study did not assess IRF5 directly. Earlier work has pointed to an enhancing effect of estradiol on IRF5 expression, with positive correlations reported between estrogen receptor and IRF5 mRNA transcripts in human pDCs, and reduced IRF5 expression observed in estrogen-receptor knockout mice (32, 33). In our cohort, baseline IRF5 levels did not correlate significantly with circulating estradiol but instead showed a strong negative correlation with circulating testosterone. Data on the direct effect of androgens on IRF5 expression remain limited and appear highly context-dependent, with androgens associated with reduced IRF5 expression in infection and cancer models (51, 52). Importantly, our correlative findings do not establish causality, and further mechanistic studies are needed to clarify whether testosterone directly regulates IRF5 expression in pDCs or acts through indirect pathways.

TNF is a principal pro-inflammatory cytokine, and an important target for anti-inflammatory therapies of some autoimmune diseases (53). Although the decline of TNFα production by pDCs over the course of GAHT with testosterone in the transgender men did not reach significance, we observed a significant association between baseline IRF5 expression, testosterone levels and TNFα-production. Our finding that baseline IRF5 expression in pDCs correlated significantly with the percentage of TNFα-production by pDCs following TLR7 stimulation is consistent with the established role of IRF5 in the TNFα signaling pathway of pDCs (34), and identifies IRF5 as a central regulator of testosterone-associated reduction of the pro-inflammatory activity of pDCs observed in transgender men. It remains unclear whether this effect is driven by rising testosterone or declining estradiol levels, or both, and testosterone may act as a common upstream modulator impacting both IRF5 expression and TNFα responses in parallel. This is consistent with findings by Seillet et al. (27), who reported increased TNFα production by pDCs in cisgender women receiving postmenopausal estradiol therapy, although other transgender cohort studies did not detect a significant decline in TNFα production by pDCs during GAHT, but rather a decreasing IFN production (28, 29). These differences can possibly be explained by different protocols used for the intracellular quantification of cytokines, as in this study we used newly implemented protocols that combined IRF5 staining with intracellular cytokine quantification. The functional relevance of pDC-derived TNFα secretion is not yet fully understood, though recent work suggests it plays an active role in the functional programming of pDCs during early activation and in shaping subsequent immune responses (54). More broadly, TNFα is a central mediator in the pathology of multiple autoimmune diseases, including rheumatoid arthritis, inflammatory bowel disease, psoriatic arthritis and psoriasis, underscored by the clinical efficacy of TNF inhibitors in these conditions (53). The correlation we observed between IRF5 expression and TNFα-producing capacity therefore suggests a testosterone-sensitive regulatory axis with relevance to autoimmune disease modulation during GAHT.

In conclusion, autoimmunity arises from a complex interplay of signaling pathways, and this study offers a focused insight into one such pathway, highlighting its potential relevance for immune regulation in transgender individuals undergoing GAHT. The observed decline in IRF5 expression in pDCs during testosterone therapy suggests a hormonally regulated mechanism that may contribute to the reduced autoimmune disease activity reported anecdotally in transgender men on GAHT, given the established role of IRF5 in driving autoimmune disease susceptibility. Several limitations of this study should be acknowledged: this study was restricted to the analysis of pDC function, relied on cryopreserved PBMCs that may affect *in vitro* cytokine responsiveness, and involved a relatively small cohort of transgender men, limiting generalizability and precluding definitive conclusions about causality. Nonetheless, by identifying a hormone-sensitive molecular pathway with direct relevance to autoimmune disease biology, this work contributes importantly to a better understanding of the immunological consequences of GAHT, with implications for transgender health and risk factors for autoimmune diseases in transgender individuals initiating GAHT.

## Materials and methods

### Study Participants and Sample Collection

All study participants (n=9) provided written informed consent to participate in this study and were assigned to pseudonyms. The study was approved by the ethics commission of the medical association Hamburg (Ethik-Kommission der Ärztekammer Hamburg, approval number PV5245). Blood samples were collected at the medical practice amedes Medizinisches Versorgungszentrum Hamburg GmbH (Hamburg, Germany), providing care for transgender men undergoing GAHT and monitoring the course of therapy. Blood samples were obtained longitudinally, with the first sample being collected before the first intramuscular injection of 1,000 mg testosterone undecanoate (Nebido, Jenapharm, Jena, Germany), and subsequent samples being collected immediately before each scheduled injection. The second injection of testosterone was administered six weeks after initiation, followed by injections at twelve-week-intervals. TP0 in the current study represents baseline values before initiating GAHT. In seven participants, the baseline blood sample was collected on the day of the first testosterone injection, while in two participants, baseline samples were collected one and five days before treatment initiation. TP3 were collected at a mean of 208 days after initiation of GAHT (range: 167 – 274 days) and immediately before administration of the fourth testosterone injection. None of the participants had any contraindication for GAHT. Participant age and therapy regime are listed in Table 1.

**Table 1.** Cohort characteristics.

| **Participants** | **Age**<br>(at GAHT onset) | **GAHT** |
|---|---|---|
| 1 | 25 | Nebido<sup>®</sup> 1000mg (i.m.) |
| 2 | 21 | Nebido<sup>®</sup> 1000mg (i.m.) |
| 3 | 19 | Nebido<sup>®</sup> 1000mg (i.m.) |
| 4 | 20 | Nebido<sup>®</sup> 1000mg (i.m.) |
| 5 | 25 | Nebido<sup>®</sup> 1000mg (i.m.) |
| 6 | 24 | Nebido<sup>®</sup> 1000mg (i.m.) |
| 7 | 26 | Nebido<sup>®</sup> 1000mg (i.m.) |
| 8 | 23 | Nebido<sup>®</sup> 1000mg (i.m.) |
| 9 | 25 | Nebido<sup>®</sup> 1000mg (i.m.) |

Peripheral blood was collected in 5x 9ml EDTA tubes and processed within 5 hours after venipuncture to preserve responsiveness of pDCs to TLR ligands (55). Plasma was separated by centrifugation and stored at -80°C for subsequent analysis. Peripheral blood mononuclear cells (PBMCs) were isolated from whole blood using Ficoll density centrifugation, as described previously (28). After isolation, PBMCs were cryopreserved and stored in liquid nitrogen storage at -170°C.

### Flow Cytometry: Sample preparation and analysis

Cells were thawed, resuspended in R-10 medium (RPMI-1640 medium Cat# 21875-091, ThermoFisher Scientific + 10% fetal bovine serum Cat# FBS-11A, Capricorn Scientific+ 2% Penicillin-Streptomycin Cat# P4333, Sigma-Aldrich) and directly stained for baseline IRF5 quantification. For cytokine measurement, PBMCs were washed and stimulated with 1 μg/ml CL097 (Cat# Tlrl-c97-5, InvivoGen), a TLR7 ligand, in R-10 medium for 5h at 37°C or left unstimulated as a control. Brefeldin-A (Cat# B7651, Sigma-Aldrich) was added after 1h of stimulation to inhibit cytokine release for intracellular cytokine detection. The staining protocol for IRF5 and cytokine quantification was based on previously published protocols adapted for this study (32, 56). PBMCs were fixed and stained using a live/dead stain (NEAR-IR) (Cat# L34976, ThermoFisher Scientific) and a mastermix containing following fluorophore-conjugated antibodies: anti-CD3 AlexaFluor700 (Cat# 300424, Biolegend), anti-CD19 BUV737 (Cat# 612757, BD Bioscience), anti-CD56 BUV395 (Cat# 563554, BD Bioscience), anti-CD14 BUV395 (Cat# 563561, BD Bioscience), anti-CD11c PE/Cyanine7 (Cat# 337216, Biolegend), anti-CD123 BV711 (Cat# 306030, Biolegend), anti-HLA-DR BV605 (Cat# 307640, Biolegend), for 15 minutes. After washing, cells were permeabilized with 0,1% Triton X-100 (Cat# 3051.3 CarlRoth) to enable subsequent intracellular and nuclear staining using a mastermix containing following antibodies: anti-IRF5 unconjugated Rabbit mAB (Cat# 76983S, Cell Signalling), anti-IFNα PE (Cat# 130-123-708, Miltenyi Biotec), anti-TNFα PerCP/Cyanine5,5 (Cat# 502926, Biolegend), anti-IFN-α[2b] V450 (Cat# 561382, BD Bioscience) for 15 minutes. After washing, the 2^nd^ antibody for detection of IRF5, anti-rabbit-IgG-Fab2 AlexaFlour488 (Cat# 4412S, Cell Signalling) was added for 10 minutes, washed again, and samples were acquired using a LSRFortessa Flow Cytometer (BD Bioscience). FCS-Files were analyzed using FlowJo software (version 10.8.1, BD Bioscience). Living pDCs were defined as LD-, CD56-, CD14-, CD19-, CD3-, CD11c-, CD123+, HLA-DR+. Doublets were excluded and unstimulated conditions served as negative controls to identify IFNα+, TNFα+ and IFNα2b+ pDCs.

### Sex hormone quantification

Sex hormone levels were quantified from frozen plasma samples of all donors at the Universitätsklinikum Schleswig-Holstein, Kiel, Germany, by mass-spectrometry using the MassChrom Steroids in Serum/Plasma Reagent Kit (Chromsystems, Cat# 72072/480).

### Statistical analysis

GraphPad Prism software version 9.4.0 (GraphPad Software, San Diego, CA, USA) was used for statistical analysis. Comparison between timepoints of longitudinal samples was calculated using Wilcoxon signed-rank test. Linear regression was calculated using Spearman rank-based correlation. P-values below 0.05 were considered significant.

## Data availability

The data reported in this paper are available from the lead contact author upon reasonable request.

## Declaration of generative AI use

During the preparation of this manuscript, Qwen1.5 72B Chat and GPT-5.4 nano were used to assist with language editing and formatting to enhance readability. All content edited with the aid of AI was reviewed, verified against original sources, and revised by the authors, who take full responsibility for the published content. Generative AI was not used for the generation, analysis, or interpretation of study data.

## Ethical approval

All procedures performed in studies involving human participants were in accordance with the ethical standards of the institutional and/or national research committee and with the 1964 Helsinki declaration and its later amendments or comparable ethical standards.

## Authors contributions

M.H. planned and conducted experiments. M.P., S.S., N.T.S. and A.P. gave important intellectual and practical input and guidance. S.G.J., B.G., J.M.C., S.Sw., L.G., L.F., P.B., M.B., A.L. and L.Fo. processed cohort blood samples. C.D. recruited participants for the cohort and provided clinical information. A.D. and J.H. provided essential support for flow cytometry. M.H. analyzed flow cytometry data and performed statistical tests. M.H. and M.A. had unrestricted access to all data. M.A. conceptualized the publication. M.H. and M.A. wrote the manuscript. The manuscript was reviewed by all authors and approved for publication.

## Acknowledgements

This study was supported by the Deutsche Forschungsgemeinschaft (DFG) Research Unit 5068 - Sex Differences in Immunity. Open Access funding was enabled and organized by the Leibniz-Gemeinschaft. We thank the core facility Fluorescence Cytometry at the Leibniz Institute of Virology, Hamburg. We express our gratitude to all individuals who agreed to participate in this study.

## List of abbreviations

GAHT: gender-affirming hormone therapy
pDCs: plasmacytoid dendritic cells
IRF5: interferon regulatory factor 5
IFN-I: type-I interferon
SLE: systemic lupus erythematosus
PBMCs: Peripheral blood mononuclear cells
MFI: Mean fluorescence intensity

## References

1. Aldridge Z, Patel S, Guo B, Nixon E, Pierre Bouman W, Witcomb GL, et al. Long-term effect of gender-affirming hormone treatment on depression and anxiety symptoms in transgender people: A prospective cohort study. Andrology. 2021;9(6):1808–16.

2. Baker KE, Wilson LM, Sharma R, Dukhanin V, McArthur K, Robinson KA. Hormone Therapy, Mental Health, and Quality of Life Among Transgender People: A Systematic Review. Journal of the Endocrine Society. 2021;5(4):bvab011.

3. White Hughto JM, Reisner SL. A Systematic Review of the Effects of Hormone Therapy on Psychological Functioning and Quality of Life in Transgender Individuals. Transgender Health. 2016;1(1):21–31.

4. Fowler JA, Warzywoda S, Franks N, Bisshop F, Wood P, Dean JA. “Ever since I knew I was trans I knew I wanted hormone therapy”: a qualitative exploration into the journey of Australian trans individuals accessing feminizing gender-affirming hormone therapy. International Journal of Transgender Health. 2024;25(4):840–54.

5. Eu B, Dawe J, Dunn M, Grace J, Lee K, Griffiths S, et al. Monitoring and reporting of adverse effects of testosterone prescribing for gender affirmation at general practice clinics - Data from the PUSH! Audit. International Journal of Transgender Health. 2024;25(4):770–7.

6. Weinand JD, Safer JD. Hormone therapy in transgender adults is safe with provider supervision; A review of hormone therapy sequelae for transgender individuals. Journal of Clinical & Translational Endocrinology. 2015;2(2):55–60.

7. Klein SL, Flanagan KL. Sex differences in immune responses. Nature Reviews Immunology. 2016;16(10):626–38.

8. Foo YZ, Nakagawa S, Rhodes G, Simmons LW. The effects of sex hormones on immune function: a meta-analysis. Biological Reviews. 2017;92(1):551–71.

9. Sciarra F, Campolo F, Franceschini E, Carlomagno F, Venneri MA. Gender-Specific Impact of Sex Hormones on the Immune System. International Journal of Molecular Sciences. 2023;24(7):6302.

10. Forsyth KS, Jiwrajka N, Lovell CD, Toothacre NE, Anguera MC. The conneXion between sex and immune responses. Nature Reviews Immunology. 2024;24(7):487–502.

11. Yalcinkaya A, Yalcinkaya R, Sardh F, Landegren N. Immune dynamics throughout life in relation to sex hormones and perspectives gained from gender-affirming hormone therapy. Frontiers in Immunology. 2025;15.

12. Campochiaro C, Host LV, Ong VH, Denton CP. Development of systemic sclerosis in transgender females: a case series and review of the literature. Clin Exp Rheumatol. 2018;36 Suppl 113(4):50-2.

13. Chan KL, Mok CC. Development of systemic lupus erythematosus in a male-to-female transsexual: the role of sex hormones revisited. Lupus. 2013;22(13):1399–402.

14. Hill BG, Hodge B, Misischia R. Lupus nephritis in a transgender woman on cross-sex hormone therapy: a case for the role of oestrogen in systemic lupus erythematosus. Lupus. 2020;29(13):1807–10.

15. Pontes LT, Camilo DT, De Bortoli MR, Santos RSS, Luchi WM. New-onset lupus nephritis after male-to-female sex reassignment surgery. Lupus. 2018;27(13):2166–9.

16. Ocon A, Peredo-Wende R, Kremer JM, Bhatt BD. Significant symptomatic improvement of subacute cutaneous lupus after testosterone therapy in a female-to-male transgender subject. Lupus. 2018;27(2):347–8.

17. Henze L, Will N, Lee D, Haas V, Casar C, Meyer J, et al. Testosterone affects female CD4+ T cells in healthy individuals and autoimmune liver diseases. JCI Insight. 2025;10(8).

18. Duarte-Delgado NP, Segura K, Gómez O, Pulido S, Tovar-Sánchez C, Bello-Gualtero JM, et al. Cytokine profiles and their correlation with clinical and blood parameters in rheumatoid arthritis and systemic lupus erythematosus. Scientific Reports. 2024;14(1):23475.

19. Khatri R, Jose A, Rajadhyaksha A, Mehta K, Nolkha N, Kini S, et al. Interferon levels and interferon-stimulated gene expression identify patient subsets with distinct clinical and immunological characteristics in systemic lupus erythematosus. Frontiers in Immunology. 2026;Volume 17 - 2026.

20. Chen Z, Liu S, Xie R, Zhang P, Feng Y. Cytokine networks and therapeutic advances in systemic lupus erythematosus. Front Immunol. 2025;16:1680418.

21. Baechler EC, Batliwalla FM, Karypis G, Gaffney PM, Ortmann WA, Espe KJ, et al. Interferon-inducible gene expression signature in peripheral blood cells of patients with severe lupus. Proc Natl Acad Sci U S A. 2003;100(5):2610–5.

22. Rönnblom L, Alm GV. Systemic lupus erythematosus and the type I interferon system. Arthritis Res Ther. 2003;5(2):68.

23. Richter P, Macovei LA, Mihai IR, Cardoneanu A, Burlui MA, Rezus E. Cytokines in Systemic Lupus Erythematosus-Focus on TNF-α and IL-17. Int J Mol Sci. 2023;24(19).

24. Choy Ernest HS, Panayi Gabriel S. Cytokine Pathways and Joint Inflammation in Rheumatoid Arthritis. New England Journal of Medicine. 2001;344(12):907–16.

25. Berghöfer B, Frommer T, Haley G, Fink L, Bein G, Hackstein H. TLR7 ligands induce higher IFN-alpha production in females. J Immunol. 2006;177(4):2088–96.

26. Meier A, Chang JJ, Chan ES, Pollard RB, Sidhu HK, Kulkarni S, et al. Sex differences in the Toll-like receptor-mediated response of plasmacytoid dendritic cells to HIV-1. Nat Med. 2009;15(8):955–9.

27. Seillet C, Laffont S, Tremollieres F, Rouquie N, Ribot C, Arnal JF, et al. The TLR-mediated response of plasmacytoid dendritic cells is positively regulated by estradiol in vivo through cell-intrinsic estrogen receptor alpha signaling. Blood. 2012;119(2):454–64.

28. Grünhagel B, Borggrewe M, Hagen SH, Ziegler SM, Henseling F, Glau L, et al. Reduction of IFN-I responses by plasmacytoid dendritic cells in a longitudinal trans men cohort. iScience. 2023;26(11):108209.

29. Lakshmikanth T, Consiglio C, Sardh F, Forlin R, Wang J, Tan Z, et al. Immune system adaptation during gender-affirming testosterone treatment. Nature. 2024;633(8028):155–64.

30. Jefferies CA. Regulating IRFs in IFN Driven Disease. Front Immunol. 2019;10:325.

31. Carreras E, Turner S, Frank MB, Knowlton N, Osban J, Centola M, et al. Estrogen receptor signaling promotes dendritic cell differentiation by increasing expression of the transcription factor IRF4. Blood. 2010;115(2):238–46.

32. Griesbeck M, Ziegler S, Laffont S, Smith N, Chauveau L, Tomezsko P, et al. Sex Differences in Plasmacytoid Dendritic Cell Levels of IRF5 Drive Higher IFN-alpha Production in Women. J Immunol. 2015;195(11):5327–36.

33. Shen H, Panchanathan R, Rajavelu P, Duan X, Gould KA, Choubey D. Gender-dependent expression of murine Irf5 gene: implications for sex bias in autoimmunity. J Mol Cell Biol. 2010;2(5):284–90.

34. Takaoka A, Yanai H, Kondo S, Duncan G, Negishi H, Mizutani T, et al. Integral role of IRF-5 in the gene induction programme activated by Toll-like receptors. Nature. 2005;434(7030):243–9.

35. Schoenemeyer A, Barnes BJ, Mancl ME, Latz E, Goutagny N, Pitha PM, et al. The interferon regulatory factor, IRF5, is a central mediator of toll-like receptor 7 signaling. J Biol Chem. 2005;280(17):17005–12.

36. Feng D, Stone RC, Eloranta M-L, Sangster-Guity N, Nordmark G, Sigurdsson S, et al. Genetic variants and disease-associated factors contribute to enhanced interferon regulatory factor 5 expression in blood cells of patients with systemic lupus erythematosus. Arthritis & Rheumatism. 2010;62(2):562–73.

37. Graham RR, Kozyrev SV, Baechler EC, Reddy MVPL, Plenge RM, Bauer JW, et al. A common haplotype of interferon regulatory factor 5 (IRF5) regulates splicing and expression and is associated with increased risk of systemic lupus erythematosus. Nature Genetics. 2006;38(5):550–5.

38. Graham RR, Kyogoku C, Sigurdsson S, Vlasova IA, Davies LRL, Baechler EC, et al. Three functional variants of IFN regulatory factor 5 (IRF5) define risk and protective haplotypes for human lupus. Proceedings of the National Academy of Sciences. 2007;104(16):6758–63.

39. Nordang GBN, Viken MK, Amundsen SS, Sanchez ES, Flatø B, Førre ØT, et al. Interferon regulatory factor 5 gene polymorphism confers risk to several rheumatic diseases and correlates with expression of alternative thymic transcripts. Rheumatology. 2012;51(4):619–26.

40. Ramírez-Bello J, López-Briceño IA, Valencia-Pacheco G, Barbosa-Cobos RE, Hernández-Molina G, Jiménez-Morales S, et al. Variants in IRF5 Increase the Risk of Primary Sjögren’s Syndrome in the Mexican Population. Int J Mol Sci. 2026;27(2).

41. Miceli-Richard C, Gestermann N, Ittah M, Comets E, Loiseau P, Puechal X, et al. The CGGGG insertion/deletion polymorphism of the IRF5 promoter is a strong risk factor for primary Sjögren’s syndrome. Arthritis & Rheumatism. 2009;60(7):1991–7.

42. Lessard CJ, Li H, Adrianto I, Ice JA, Rasmussen A, Grundahl KM, et al. Variants at multiple loci implicated in both innate and adaptive immune responses are associated with Sjögren’s syndrome. Nature Genetics. 2013;45(11):1284–92.

43. Kristjansdottir G, Sandling JK, Bonetti A, Roos IM, Milani L, Wang C, et al. Interferon regulatory factor 5 (IRF5) gene variants are associated with multiple sclerosis in three distinct populations. Journal of Medical Genetics. 2008;45(6):362.

44. Zhao W, Yue X, Liu K, Zheng J, Huang R, Zou J, et al. The status of pulmonary fibrosis in systemic sclerosis is associated with IRF5, STAT4, IRAK1, and CTGF polymorphisms. Rheumatology International. 2017;37(8):1303–10.

45. Chua KH, Lian LH, Khor WC, Lee WS, Hilmi I, Goh KL, et al. Association between genetic polymorphisms in interferon regulatory factor 5 (IRF5) gene and Malaysian patients with Crohn’s disease. Journal of Digestive Diseases. 2015;16(4):205–16.

46. Karami N, Wigren E, Preger C, Gallini R, Gunnarsson I, Svenungson E, et al. Sensitive detection of plasma interferon regulatory factor-5 (IRF5) by solid-phase proximity ligation assay validates IRF5 high and low subgroups in patients with systemic lupus erythematosus. Scand J Rheumatol. 2026;55(3):184–90.

47. Yu X, Rehman AU, Dang L, Zhang X, Liu J, Xiong X, et al. Interferon regulatory factor 5: a potential target for therapeutic intervention in inflammatory diseases. Frontiers in Immunology. 2025;Volume 16 - 2025.

48. Vinuesa CG, Shrotri M, Rahman A. TLR7 in systemic lupus erythematosus: genetics and emerging therapies. Nature Reviews Rheumatology. 2026;22(8):479–95.

49. Jenks SA, Cashman KS, Zumaquero E, Marigorta UM, Patel AV, Wang X, et al. Distinct Effector B Cells Induced by Unregulated Toll-like Receptor 7 Contribute to Pathogenic Responses in Systemic Lupus Erythematosus. Immunity. 2018;49(4):725–39.e6.

50. Brown GJ, Cañete PF, Wang H, Medhavy A, Bones J, Roco JA, et al. TLR7 gain-of-function genetic variation causes human lupus. Nature. 2022;605(7909):349–56.

51. Acidereli H, Turut FA, Cevik O. Acetylation of interferon regulatory factor-5 suppresses androgen receptor and downregulates expression of Sox2. Cell Biochemistry and Function. 2021;39(5):667–78.

52. de Oliveira Rekowsky LL, de Oliveira DT, Cazzaniga RA, Magalhães LS, Albuquerque LF, Araujo JMS, et al. Influence of Testosterone in Neglected Tropical Diseases: Clinical Aspects in Leprosy and In Vitro Experiments in Leishmaniasis. Tropical Medicine and Infectious Disease. 2023;8(7):357.

53. Jang DI, Lee AH, Shin HY, Song HR, Park JH, Kang TB, et al. The Role of Tumor Necrosis Factor Alpha (TNF-α) in Autoimmune Disease and Current TNF-α Inhibitors in Therapeutics. Int J Mol Sci. 2021;22(5).

54. Abbas A, Vu Manh T-P, Valente M, Collinet N, Attaf N, Dong C, et al. The activation trajectory of plasmacytoid dendritic cells in vivo during a viral infection. Nature Immunology. 2020;21(9):983–97.

55. Meier A, Fisher A, Sidhu HK, Chang JJ, Wen TF, Streeck H, et al. Rapid loss of dendritic cell and monocyte responses to TLR ligands following venipuncture. J Immunol Methods. 2008;339(2):132–40.

56. Beisel C, Jordan-Paiz A, Kollmann S, Ahrenstorf AE, Padoan B, Barkhausen T, et al. Sex differences in the percentage of IRF5 positive B cells are associated with higher production of TNF-alpha in women in response to TLR9 in humans. Biol Sex Differ. 2023;14(1):11.

